# Prefrontal cortical EphA2 receptor activation drives female-biased behavioural, cellular and circuit changes associated with depression

**DOI:** 10.64898/2026.12.06.771702

**Authors:** Rachel-Karson Thériault, Marina Wakid, André M. Pessoni, Joshua D. Manduca, Talen C. Mueller, Evan T. Spangenberg, Agostino Bordignon, Caitlin J. Nolan, Jasmin Lalonde, Benoit Labonté, Naguib Mechawar, Ian C. Tobias, Melissa L. Perreault

## Abstract

Major depressive disorder is more prevalent in women than men. The EphA2 receptor (EphA2R), a receptor tyrosine kinase involved in cellular signalling, inflammation, and vascular function may contribute to depression-relevant neurobiology. We investigated the effects of acute prefrontal cortex (PFC) EphA2R activation on behaviour, corticolimbic activity, and hippocampal (HIP) gene expression in male and female rats and examined EphA2R-related gene expression in human post-mortem datasets. Intra-PFC administration of an EphA2R-activating peptide induced depression- and anxiety-related behavioural changes selectively in female rats, without detectable effects on locomotion or sucrose preference. Local field potential recordings revealed female-biased changes in corticolimbic oscillatory activity, including suppressed HIP theta power, and interregional coherence. In female rats, EphA2R activation reduced c-Fos expression in HIP and enhanced transcriptional patterns involving inflammatory and innate immune processes, as well as mitochondrial respiratory-chain pathways. In human microvessel-enriched ventromedial PFC, *Epha2* expression was reduced in females with major depressive disorder and a history of early-life adversity compared with healthy controls. Together, these findings identify EphA2R signalling as a potential contributor to female-biased neurobiological changes relevant to depression, supported by convergent behavioural, circuit, molecular, and human post-mortem evidence.

## INTRODUCTION

Major depressive disorder (MDD) is a heterogeneous psychiatric disorder involving disturbances in mood, motivation, and cognition. The development of depression, which arises through interactions between genes, biology, and the environment, is more prevalent in women than in men, and sex differences in stress responsivity and resilience may contribute to this disparity ^1,2^. Identifying molecular pathways that influence stress-relevant neural circuits in a sex-dependent manner may therefore help clarify how vulnerability emerges and reveal potential targets for intervention.

Erythropoietin-producing hepatocellular (Eph) receptors are the largest known family of transmembrane tyrosine kinase receptors^1^. These receptors along with their membrane-tethered ligands, ephrins, are widely expressed in the brain and known to play important roles in neurodevelopment such as in neuronal growth and proliferation, axonal growth cone guidance, synapse formation, and cell survival^2,3^. Eph-ephrin interactions can initiate forward signalling through the receptor and reverse signalling through the ligand, allowing these proteins to regulate cellular communication and tissue organization ^3–5^. Although Eph receptors are well established as regulators of nervous system development, they also contribute to adult neural function including synaptic organization, dendritic spine morphology, plasticity, and interactions between neurons and glia ^6,7^. Eph receptor signalling has additionally been implicated in inflammation, myelination, and cellular responses to injury ^8^. These diverse functions suggest that Eph-ephrin signalling may influence processes relevant to psychiatric disorders through its effects on neural communication, cellular organization, and neuroimmune regulation. Indeed, there is some evidence in support of a role for Eph-ephrin signalling in depression. For example, the EphA4 receptor in hippocampus (HIP) has been implicated in demyelination and depression-related behaviours in mice, supporting the broader possibility that Eph receptor signalling contributes to biological processes relevant to mood disorders ^9^.

Among the Eph receptors, the EphA2 receptor (EphA2R) is of particular interest because of its established role in vascular biology. In the adult brain, EphA2R expression is enriched in cells associated with the microvasculature, including endothelial cells, although expression is not restricted to these cells ^10,11^. In endothelial cells, EphA2R activation can promote inflammatory responses and influence vascular barrier integrity ^8^. EphA2R has also been implicated in blood-brain barrier disruption in a murine model of cerebral malaria, supporting a role for this receptor in neurovascular responses to inflammation ^12^. These functions may be relevant to depression because the neurovascular unit provides a dynamic interface between the circulation and brain tissue, regulating the exchange of nutrients and circulating biological factors while contributing to inflammatory responses and the maintenance of neuronal homeostasis ^13,14^.

The prefrontal cortex (PFC) is central to the regulation of emotional behaviour, cognitive control, and adaptive responses to stress. Through its interactions with the HIP, cingulate cortex (Cg), nucleus accumbens (NAc), amygdala, and other limbic structures, the PFC participates in networks that regulate emotional processing, reward, contextual memory, and stress responses. Disruption of these networks has been associated with depression and other stress-related psychiatric conditions ^1,15,16^. Given the evidence implicating the EphA2R in the regulation of inflammation and vascular permeability, in the present study we therefore investigated the effects of acute PFC EphA2R activation in rats on depression- and anxiety-like behaviour and the associated changes in circuit function. We also examined transcriptional responses in the HIP to identify biological pathways associated with EphA2R activation in each sex. Finally, we analyzed human post-mortem brain transcriptomic data to investigate Eph-ephrin-associated molecular changes in depression, including *Epha2* expression and related pathways in microvessel-enriched ventromedial PFC (vmPFC) tissue from females with depression and a history of early life adversity (ELA).

## MATERIALS AND METHODS

### Cell Culture and Treatment

Human embryonic kidney (HEK) 293T cell lines (American Type Culture Collection, Manassas, USA) were grown in Dulbecco’s Modified Eagle medium (DMEM) (Sigma-Aldrich) supplemented with 10% HyClone FetalClone Serum (FCS), penicillin (50 units/mL), and streptomycin (50 μg/mL) and maintained at 37°C with 5% CO2. HEK 293T cells were plated at a density of 5 X 10^5^ cells/well onto Corning 6-well plates until 50-80% confluence, followed by transfection with Lipofectamine 2000 (Invitrogen) mixed into Opti-MEM (Invitrogen) at a 2:1 ratio and incubated alongside 1 µg of the EphA2R DNA plasmid per well.

### Peptide validation

There are presently no commercially available selective EphA2R agonists. Therefore, to activate the EphA2R, a nanomolar peptide agonist βA-WLA-YRPK-bio (GenScript, Piscataway, NJ, USA) originally engineered to have high potency and selectivity for the ephrin-A ligand binding domain of the human EphA2R ^17^ was used. The rat EphA2R has 93% sequence homology with the human EphA2R. To validate the ability of the peptide to activate the rat EphA2R, WLA was reconstituted in Ultra-Pure DNase/RNase-free water (ThermoFisher, Mississauga, ON), aliquoted and frozen at -80°C. The stock concentrations for the reconstituted peptide were 2.1 mM for HEK 293T cell treatments and 5.3 mM for intra-PFC infusions in animals. HEK 293T cell cultures were treated with fresh serum/antibiotic free DMEM supplemented with varying concentrations of the reconstituted βA-WLA-YRPK-bio peptide.

### Animals

Adult male and female Wistar rats (Charles River, Mattawan, MI, USA) weighing 225-275 grams at the beginning of the experiment were used. Animals were pair housed prior to surgical implantation and singly housed post-surgery in a temperature-controlled colony room, maintained on a 12 h reverse light/dark cycle (800 h lights off; 2000 h lights on) with *ad libitum* access to food and water. Animals that did not undergo surgery were pair housed throughout experimentation. Behavioural testing was conducted during the dark phase of the day-night cycle. Animals were handled for a minimum of 6 days prior to the start of the experiment. All procedures were approved by the Animal Care Committee of the University of Guelph and carried out in accordance with the recommendations of the Canadian Council on Animal Care.

### Surgeries

Rats were anesthetized with isoflurane, administered carprofen (5 mg/kg, s.c.) and secured in a stereotaxic frame. Custom electrode microarrays were built using pre-fabricated Delrin templates and stainless steel wires (A-M Systems: 791600, 0.008”)^18,19^ and implanted into the Cg (AP: +1.9 mm, ML: ±0.5 mm, DV: -2.8 mm), the NAc (AP: +1.9 mm, ML ±1.2 mm, DV: -6.6 mm) and the CA1 region of the dorsal HIP (AP: -3.5 mm, ML: ±2.5 mm, DV: -2.6 mm). Bilateral 26-gauge indwelling cannula guides (P1 Technologies, Roanoke, VA, USA) were also incorporated into the microarray and implanted into the PFC (AP: +3.2 mm, ML: ±0.6 mm, DV: - 3.8 mm). A ground screw was implanted into the skull behind lambda and additional anchor screws were attached to the skull and secured with dental cement. Dummy cannulas (0.008 inch in diameter, P1 Technologies) were placed into the guide cannulas and removed only during infusions. All animals received once daily carprofen injections for 72 h post-surgery and were allowed to recover in their home cage for a minimum of 7 days prior to experiments being performed. Cannula and electrode placements were verified post-mortem.

### *In Vivo* Experimental Procedures

#### Estrous Cycling

To assess estrous cycling, female animals underwent vaginal lavage (100-200 μL 0.9% saline) at least 1 h prior to behavioural testing and local field potential (LFP) recordings, as previously described ^20^. Vaginal cells were subsequently analyzed under a microscope (Etaluma, San Diego, CA, USA) at 4X and 10X magnification to determine the estrous stage.

#### Peptide Administration

Rats received bilateral infusions of the peptide βA-WLA-YRPK-bio (5 nmoles/side) or vehicle (Ultra-Pure DNase/RNase-free water). During the infusions, dummy cannulas were removed, and 33-gauge infusion cannulas (P1 Technologies) that extended 1 mm past the guide cannula were inserted. Two 25 μL Hamilton syringes were attached to polyethylene tubing holding the infusion cannulas and fastened to a dual syringe pump (Chemyx, Stafford, TX, USA) set to deliver 1 μL of infusate at a rate of 0.33 μL/min. Infusion cannulas were left in for an additional 1 min to allow for total diffusion of the infusate and were then removed and replaced with the dummy cannulas. During habituation sessions, mock infusions of vehicle were administered. For the peptide validation study, female rats were administered the peptide (30 nmoles, i.c.v.) and cortical tissue dissected 20 minutes later.

#### Electrophysiology

LFP recordings (Wireless 2100-system, Multichannel Systems) were performed in awake animals in clear plexiglass boxes (18” x 18” x 18”), as previously reported ^20^. Recordings were collected for 15 min prior to the intra-PFC infusion (baseline) and for 45 min immediately post-infusion at a rate of 1000 samples/s. Routines from the Chronux software package for MATLAB (MathWorks) were used to analyze the spectral power of LFP oscillations in each region and coherence between regions. Recordings were segmented, denoised and low-pass filtered to remove frequencies greater than 100 Hz. Continuous multitaper spectral power for the normalized data (to total spectral power) and coherence was calculated for delta (1-4 Hz), theta (> 4-12 Hz), beta (> 12-30 Hz), low gamma (> 30-60 Hz), and high gamma (> 60-100 Hz) unless otherwise stated.

#### Forced Swim Test

The forced swim test (FST) was used to assess despair-like behaviour ^21,22^. Animals first underwent a pre-test in which they were placed in a plexiglass cylinder of water (30 cm diameter, 24 ±1°C) filled to the height of 35 cm for 15 min. 24 h later, animals were placed again in the water-filled cylinder for 5 min. Animals were towel dried and placed back in their home cage, and the water was changed after every animal. For subsequent scoring, the following parameters were measured at 5 sec intervals: climbing (front paws breaking the water surface in attempt to escape), swimming (movement of limbs paddling across the water) and immobility (passive floating with movements necessary to keep nose above water).

#### Elevated Plus Maze

Anxiety-like behaviour was assessed using the elevated plus maze (EPM) (Harvard Apparatus) ^20,23^. The EPM was black plexiglass with a central square and two sets of opposing closed and open arms (50 cm x 10 cm). Animals were placed in the centre square of the maze (head facing an open arm) and allowed to explore for 10 min. Behaviour was recorded and tracked using ANY-maze software (Stoelting Co.) and the following parameters were measured: the number of open and closed arm entries and total time spent in the open and closed arms. Locomotor activity was also measured in the EPM, and the ANY-maze software was used to measure time spent active and inactive.

#### Sucrose Preference Test

The sucrose preference test (SPT) was used to assess anhedonia-like behaviour ^20,23^. Three days prior to testing, two bottles of 1% (w/v) sucrose solution were placed in each cage for 24h to habituate to the sucrose solution. For the following 24h, one bottle of sucrose solution was replaced with water. Once habituation was complete, animals were deprived of food and water for 24h, after which the SPT was conducted. Animals were given two pre-weighed bottles: one containing 1% sucrose solution and one containing water. To minimise egocentric orientation bias, bottles were counterbalanced between cages and switched every 15 min. The two bottles were re-weighed after 1h of testing. The percent sucrose preference (volume sucrose solution consumed/total volume consumed * 100) was calculated.

### Immunoblotting

To validate the EphA2R peptide *in vitro,* HEK 293T cells were lysed in 50 μL of RIPA buffer at 15 min post-treatment. Animals that received intra-PFC infusions of the EphA2R peptide were decapitated 75 min post-infusion, after which the PFC was extracted and homogenized in 200 μL of 5:2 hypotonic buffer. All buffers contained added protease and phosphatase inhibitors. All samples were centrifuged at 17530 x *g* for 20 min at 4°C. Supernatants were then transferred to new tubes and lysates were stored in aliquots at -80°C until time of analysis. Protein concentrations were determined using the Bradford assay (Bradford, 1976). Protein samples (25-40 μg) were loaded onto a 10% sodium dodecyl sulfate (SDS) polyacrylamide gel for electrophoresis at 110V using a Mini-PROTEAN Tetra cell system (Bio-Rad, Mississauga, ON). Proteins were then transferred at 25V for 30 min onto polyvinylidene difluoride (PVDF) membrane (Bio-Rad) using a Trans-Blot SD Turbo apparatus (Bio-Rad). Membranes were briefly washed in tris-buffered saline (TBS) with 0.1% Tween-20 (TBS-T) and then blocked in either 5% non-fat milk or 5% BSA (ThermoFisher) in TBS-T for 1h at room temperature. Following blocking, membranes were washed twice with TBS-T and incubated overnight at 4°C in primary antibody. Blots were washed three times with TBS-T, incubated with horseradish peroxidase (HRP)-conjugated polyclonal secondary antibody (1:6,000, Bio-Rad) in milk or BSA for 1h at room temperature, and then washed three times with TBS. Bands were visualized using Clarity enhanced chemiluminescence (ECL) (Bio-Rad) on a ChemiDoc MP imaging system (Bio-Rad). The following primary antibodies were used: pEphA2R (1:1000, Invitrogen, PA5-105548), EphA2R (1:800, Cell Signaling, 6997), pEphA4 receptor (1:4000, Invitrogen, PA5-105119), EphA4 receptor (1:4000, Invitrogen, PA527998), pEphB1/2 receptors (1:1000, Abcam, ab61791), p-ephexin-1 (1:1000, Abcam, ab157594), ephexin-1 (1:1000, Abcam, ab157593), and β-actin (1:40000, Abcam, ab8227).

### c-Fos Immunohistochemistry

A distinct cohort of rats (n = 6/group) received a single intra-PFC infusion of EphA2R peptide (5.3 nmoles/side) or VEH and perfused 75 min later. Fluorescence immunohistochemistry was performed on paraformaldehyde-fixed floating coronal sections (30 μm) from perfused rat brain. Free-floating coronal sections were blocked (10% goat serum, 1% bovine serum albumin, 0.1% Triton-X in 0.05 M phosphate buffered saline (PBS)) and then incubated for 60 h at 4°C with primary c-Fos antibody (1:200, Cell Signaling, 2250) in buffer (2% goat serum, 0.01% Triton-X in 0.05 M PBS) ^19^. After three washes with 0.05 M PBS, the samples were incubated with anti-rabbit Alexa Fluor 488 secondary antibody (1:400, Fisher Scientific Canada) for 2 h at room temperature. After three washes, the sections were slide-mounted and the images were acquired using an Olympus FV1200 confocal microscope with 20X objective. Cell counting was performed using Fiji (ImageJ). Briefly, for each image, background noise was subtracted, the Triangle method of auto threshold was applied, and the Analyze Particles function was performed.

### RNA-seq in Rat Brain Tissue

#### RNA-seq Library Preparation and Sequencing

A separate cohort of rats (n = 6-7/group) received a single intra-PFC infusion of EphA2R peptide (5.3 nmoles/side) or VEH. 75 min post-infusion, animals underwent rapid decapitation and HIP tissue was dissected. Total RNA was isolated from HIP tissue of male and female animals using the RNeasy Plus Mini Kit (Qiagen, Hilden, Germany) (N = 6-7/group). RNA quantity and quality were assessed by NanoDrop ND-1000 (260/280>2; ThermoScientific) and by RNA ScreenTape (RIN≥7; Agilent). PolyA mRNA sequencing libraries were prepared using the NEBNext Ultra II Directional polyA mRNA library kit (New England Biosciences, Ipswich USA) by the Next Generation Sequencing service at The Centre for Applied Genomics (The Hospital for Sick Children, Toronto, Canada). Libraries were sequenced to an average depth of 50 million reads per sample on part of a NovaSeq X 10B flow cell in paired-end 150 bp mode (Illumina, San Diego, USA).

#### RNA-seq Data Processing

Initial per-read quality assessment of raw RNA-seq reads was performed using FastQC ^24^, and summary quality metrics were aggregated across samples with MultiQC^25^. Bulk RNA-seq data were processed with the nf-core/rnaseq pipeline (version 3.14.0)^26,27^ executed with Nextflow (version 23.10.2) ^28^ and utilizing reproducible software environments from Bioconda, Biocontainers, and Apptainer. Briefly, adapter removal and quality trimming of reads was performed with fastp ^29^. Reads were initially mapped to the latest reference rat genome (mRatBN7.2) with STAR in splice-aware mode using the Ensembl release 110 gene annotations ^30^. Transcript-level quantification was performed with Salmon in mapping-based mode using the STAR transcriptome-aligned BAM files as input to account for decoy transcripts of unexpected origin ^31^. Transcript-level estimates from Salmon were summarized to gene-level counts using tximport^32^.

#### Rat RNA-seq Data Analysis

The resulting gene-by-sample count matrix was used in DESeq2^33^ to perform library depth normalization and pairwise differential gene expression analysis. To identify genes exhibiting variability attributable to sex, treatment, or their interaction, we fit three separate DESeq2 models isolating each effect and selected genes exceeding expression and fold change thresholds from each. The union of these gene sets was used for hierarchical clustering of normalized expression values across all samples and a heatmap was rendered with pheatmap^34^. To visualize differentially expressed protein-coding genes, transcripts annotated as pseudogenes and non-coding RNAs with unknown functions were filtered out and volcano plots of genes with a p-value < 0.05 and an absolute log₂ fold-change (log₂FC) threshold of 0.4 were generated using EnhancedVolcano ^35^. To visualize biological processes and pathways, gene set enrichment analysis was performed and enrichment plots visualized using clusterProfiler^36^.

Summarized RNA-seq counts from rat tissue samples were adjusted to library size using DESeq2’s median of ratios method of normalization. Variably expressed genes were called using the cutoffs baseMean > 15, abs(log2FoldChange) > 0.415, p-value < 0.05. For differential gene expression analysis, adjusted p-values were computed using the Benjamini and Hochberg method for controlling the false discovery rate (FDR). For analysis of interaction between sex and treatment variables, the model design formula was ∼ Sex:Treatment. P values were extracted from a negative binomial regression model by Wald χ2 tests. Gene set enrichment analysis on RNA-seq data was performed by ranking genes according to their log2FC. The function “gseGO” was used with the following parameters: OrgDb = org.Rn.eg.db, keyType = ‘SYMBOL”, ont = ‘BP”, pAdjustMethod = ‘BH”, pvalueCutoff = 0.05, qvalueCutoff = 0.05. For analysis of the transcriptomic response to peptide treatment for each sex we used the following model design formula ∼ treatment. Raw RNA-sequencing data and the processed count matrix are available on the Gene Expression Omnibus (GEO) under accession GSE353283.

### RNA-seq in Bulk Human Brain Tissue

Lists of differentially expressed genes (DEGs) from human post-mortem brain tissue analysis were obtained from a publicly available dataset (see Supplementary Tables 5 and 6 ^37^). These lists included DEGs in both males and females with MDD across six brain regions including the anterior insula (aIns), orbitofrontal cortex (BA11), ventromedial prefrontal cortex (BA25), dorsolateral prefrontal cortex (BA8/9), nucleus accumbens (NAc) and subiculum (subic). For each comparison, genes were classified as upregulated or downregulated according to the sign of the log fold change (logFC, either logFC>0 or logFC<0), and genes with nominal p<0.1 were included in downstream analyses.

Gene Ontology (GO) enrichment analyses were performed separately for each comparison using the *g:Profiler2* R package ^38^. The DEG lists were submitted for comparison with the package’s Homo sapiens annotation database. Unordered enrichment analyses were conducted using the gost() function with FDR correction. To identify biological processes associated with a predefined list of candidate genes (*Akt1, Akt2, Akt3, Arhgef16, Cdc42, Cldn4, Cldn5, Ctnnb1, Efna1, Efna3, Efna5, Epha2, Epha4, Ephb2, Gsk3a, Gsk3b, Ngef, Rac1, RhoA, and Rhog*), the overlap between the genes contributing to each enriched GO term and the candidate gene list was obtained. GO terms containing at least one candidate gene were retained, and the corresponding overlapping genes were transferred to a new file.

Gene Set Enrichment Analysis (GSEA) was performed using the *fgsea* R package^39^. Gene sets corresponding to gene ontology biological processes (GO:BP) were obtained from the *msigdbr* package using the molecular signatures database (MSigDB) C5 collection. For each comparison, all genes were ranked by the reported t-statistic. Genes with missing annotations were removed, and duplicated gene symbols were collapsed by retaining the value with the largest absolute t-statistic. Ranked gene lists were analyzed using the fgsea() function with pathway size thresholds from 15 to 500 and exact permutation-based p-value estimation. GSEA was conducted using the complete ranked transcriptome. Following enrichment analysis, leading-edge genes were extracted for each pathway, and pathways were retained when they met an FDR-adjusted significance threshold of 0.05 and contained at least one candidate gene within the leading-edge subset. For each significant pathway, the identity and number of candidate genes contributing to the enrichment signal were recorded.

### RNA-seq in Human Brain Neurovascular Unit

Previously published RNA-seq data from depressed suicides with histories of ELA (male: n = 17; female: n = 7) and healthy controls (male: n = 13; female: n = 8)^40^ were used to investigate *EPHA2* expression at the neurovascular unit (NVU) and its association with ELA. Post-mortem brain tissue was donated to the Douglas-Bell Canada Brain Bank (www.douglasbrainbank.ca; Montreal, Canada) with written informed consent from next of kin in collaboration with the Quebec Coroner’s Office, and research use was approved by the Douglas Hospital Research Ethics Board. Donor phenotyping and ELA characterization were performed as previously described^40^. Presence of any neurological/neurodegenerative disease reported in clinical files constituted an exclusion criterion. Individuals were all Caucasians of French-Canadian descent.

### Tissue dissections and microvessel isolation

Grey matter samples were microdissected from the ventromedial prefrontal cortex (vmPFC) on fresh-frozen 0.5-cm-thick coronal sections, guided by a human brain atlas corresponding to Brodmann areas 11 and 12. Samples were stored frozen at -80 °C until further use. To capture the full multicellular composition of the neurovascular unit (NVU), microvessels were enriched and isolated using the protocol developed by Wakid et al.^40,41^. This gentle brain tissue dissociation method preserves microvessel structural integrity and multicellular composition while yielding high-quality, high-yield preparations suitable for downstream high-throughput analyses.

### Differential gene expression analysis of the human NVU

Lists of DEGs were obtained from previously published bulk RNA-seq data generated from post-mortem vmPFC (BA25) microvessel-enriched samples^40^. These DEGs were identified separately in male and female subjects with MDD and histories of ELA, relative to healthy controls. Genes were classified as upregulated or downregulated based on the direction of their log₂ fold change (log₂FC > 0 or < 0, respectively). Only genes with a Benjamini-Hochberg-adjusted p-value (FDR < 0.05) and an absolute log₂ fold change ≥ log₂(1.1) were retained for downstream analyses.

### *Epha2* expression analysis

For the present study, subject-level *Epha2* expression values were extracted as DESeq2-normalized counts from the previously published differential gene expression analysis⁴¹. These counts, from male (CTRL, n = 13; ELA, n = 17) and female (CTRL, n = 8; ELA, n = 7) subjects were plotted separately by sex and compared between healthy controls and depressed suicides with histories of ELA.

### Sex-by-ELA interaction analysis

To determine whether ELA-associated expression changes interact with sex, a pooled DESeq2 model including a model design formula ∼ Sex:Group was used, adjusting for age, tissue pH, post-mortem interval and six surrogate variables estimated using *sva::svaseq*, following the approach described previously⁴¹. Wald χ2 interaction p-values were adjusted across genes using the Benjamini-Hochberg method. Robustness was assessed using a DESeq2 likelihood-ratio test, an approximate comparison of the original sex-specific DESeq2 estimates.

### Gene set enrichment analysis

GSEA was performed using *fgsea*^39^ on the female DESeq2 differential expression results⁴¹, with genes ranked by their DESeq2 test statistic. Genes with missing statistics were excluded, and duplicate gene symbols were collapsed by averaging their statistics. The complete ranked list of retained genes was analysed against Reactome pathway gene sets obtained from the *msigdbr* package (MSigDB; C2:CP) and Brain.GMT⁴³, a curated collection of brain-related functional gene sets, using a minimum gene-set size of 15 and a maximum of 500. Pathway enrichment was assessed using normalised enrichment scores (NES) and Benjamini-Hochberg-adjusted p-values (FDR < 0.05).

### Statistical analyses

Normality tests and Levene’s test for equality of variance were used. For all behavioural data, means were compared between vehicle- and peptide-treated animals within each sex using independent-samples Student’s t-tests. For LFP data, routines from the Chronux software package (MATLAB, MathWorks) were used to extract individual frequency bands. Statistical analysis of LFP data was performed within each sex using a two-way mixed model repeated measures with Treatment as the between-subjects factor and Time as the within-subjects factor with a Geisser-Greenhouse correction for sphericity. For ephexin-1 analysis, each band was analyzed by densitometry. To normalize exposure variability between blots, bands were expressed as a percent amount of total protein on the blot. Western blot data and c-Fos immunohistochemistry were analyzed using a two-way ANOVA with Sex and Treatment as the between-subjects effects followed by Tukey or Games-Howell post-hoc comparisons. Computations were performed using GraphPad prism software and are expressed as mean ± SEM or percent vehicle male ± SEM.

## RESULTS

### PFC EphA2R activation alters neuronal oscillatory activity with predominant effects in females

The experimental timeline is depicted in Figure 1A. To determine the effects of PFC EphA2R activation on neuronal oscillatory activity, selectivity of the peptide βA-WLA-YRPK-bio needed to be first evaluated in HEK 293T cells. The effect of incubation for 15 minutes with various concentrations of the peptide on phosphorylation of Tyr^588^, a conserved autophosphorylation site in the EphA2 juxtamembrane segment, is shown in Figure 1B. The peptide induced a concentration dependent elevation in Tyr^588^ phosphorylation with an EC50 of 110 nM (Fig. 1B). Intracerebroventricular administration of the activating peptide (30 nmol) to female rats increased PFC Tyr^588^ phosphorylation 20 minutes post-injection but did not alter phosphorylation levels of EphB1/2 receptors (Fig. 1C).

**Figure 1.**
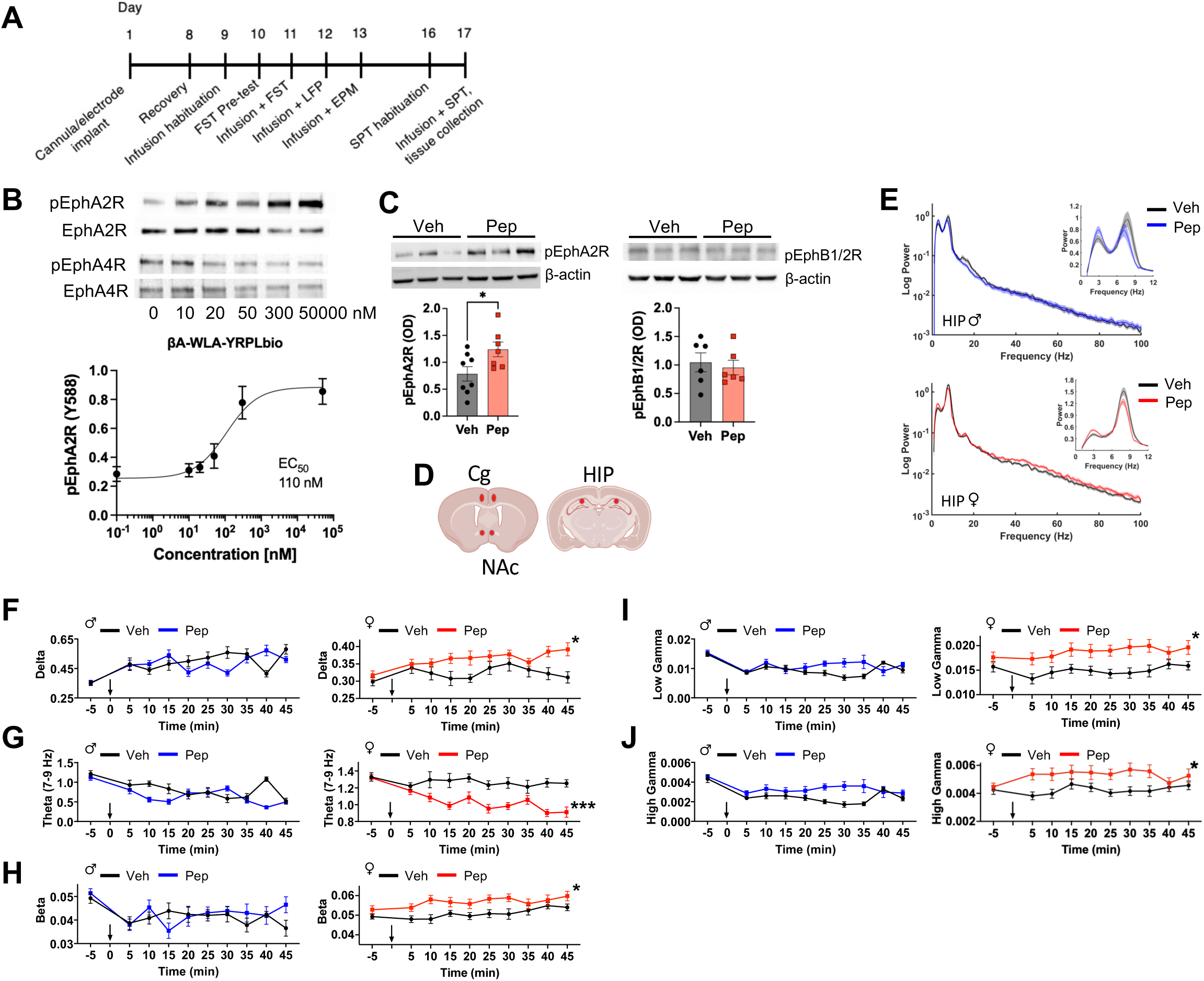
Female-specific effects of PFC EphA2R activation on HIP spectral power. (A) Experimental timeline, (B) Concentration-response curve for peptide (Pep)-induced EphA2R phosphorylation at Y588, showing an estimated EC₅₀ of 110 nM. The activating peptide had no effect on EphA4 receptor (EphA4R) phosphorylation. (C) Intracerebroventricular EphA2R peptide administration (30 nmol) increased PFC EphA2R phosphorylation but not that of EphB1/2 receptors, (D) Schematic of bilateral electrode placement sites into the cingulate cortex (Cg), dorsal hippocampus (HIP) and nucleus accumbens (NAc), (E) HIP power spectra in male (upper panel) and female (lower panel) following intra-PFC vehicle (Veh) or peptide (5nmol/side) administration, (F-J) Time courses showing peptide-induced elevations in delta, beta, low-gamma, and high-gamma power, and a reduction in theta power, in female (right panels) but not male (left panels). Arrows indicate time of peptide or vehicle administration. Spectra are represented as means with jackknife estimates of the SEM shown as the shaded areas. Quantified data are expressed as means ± SEM. *p<0.05, ***p<0.001 indicates a significant Treatment effect, linear mixed model.

The effect of acute intra-PFC EphA2R peptide agonist infusion on spectral power within the HIP, NAc and Cg were examined with the regions of electrode placements shown in Figure 1D. Power spectra from the HIP taken 15 minutes post-infusion showed female-specific alterations across most frequency bands (Fig. 1E), with pre- and post-infusion time courses for each of the frequencies depicted in Figure 1F-J. Compared to vehicle-treated controls, female rats receiving intra-PFC peptide showed elevated delta (*F*(1,37) = 4.9, p = 0.033), beta (*F*(1,38) = 5.2, p = 0.028), low gamma (*F*(1,37) = 6.3, p = 0.017), high gamma (*F*(1,40) = 5.4, p = 0.025) and suppressed theta power (7-9 Hz, *F*(1,40) = 18.8, p < 0.001) in the HIP. No significant effects of intra-PFC EphA2R peptide treatment were observed in the HIP of male rats. There were also no effects of peptide treatment on oscillatory power in the NAc of either sex (Fig. S2A-F). In the Cg, only a suppression in theta power was evident in the male rats following peptide treatment (*F*(1,34) = 5.8, p = 0.021), with no other changes in the male or female rats observed (Fig. S2G-L).

We next sought to evaluate the effect of PFC EphA2R activation on inter-regional communication through coherence. HIP-Cg spectra for male and female rats 15 minutes post peptide infusion are shown in Figure 2A. Time-dependent peptide-induced alterations in HIP-Cg coherence showed no effects in the male rats (Fig. 2B, C and Fig. S3A-C). In the female animals, however, EphA2R activation elevated HIP-Cg coherence in the theta frequency (4-9 Hz) (*F*(1,36) = 11.0, p = 0.002) (Fig. 2B, C). In the delta band (Fig. 2C) or the higher frequencies, there were no effects of peptide administration in the female animals (Fig. S3A-C). Administration of the peptide also did not influence synchrony between HIP theta-Cg gamma bands (Fig. 2D, E).

**Figure 2.**
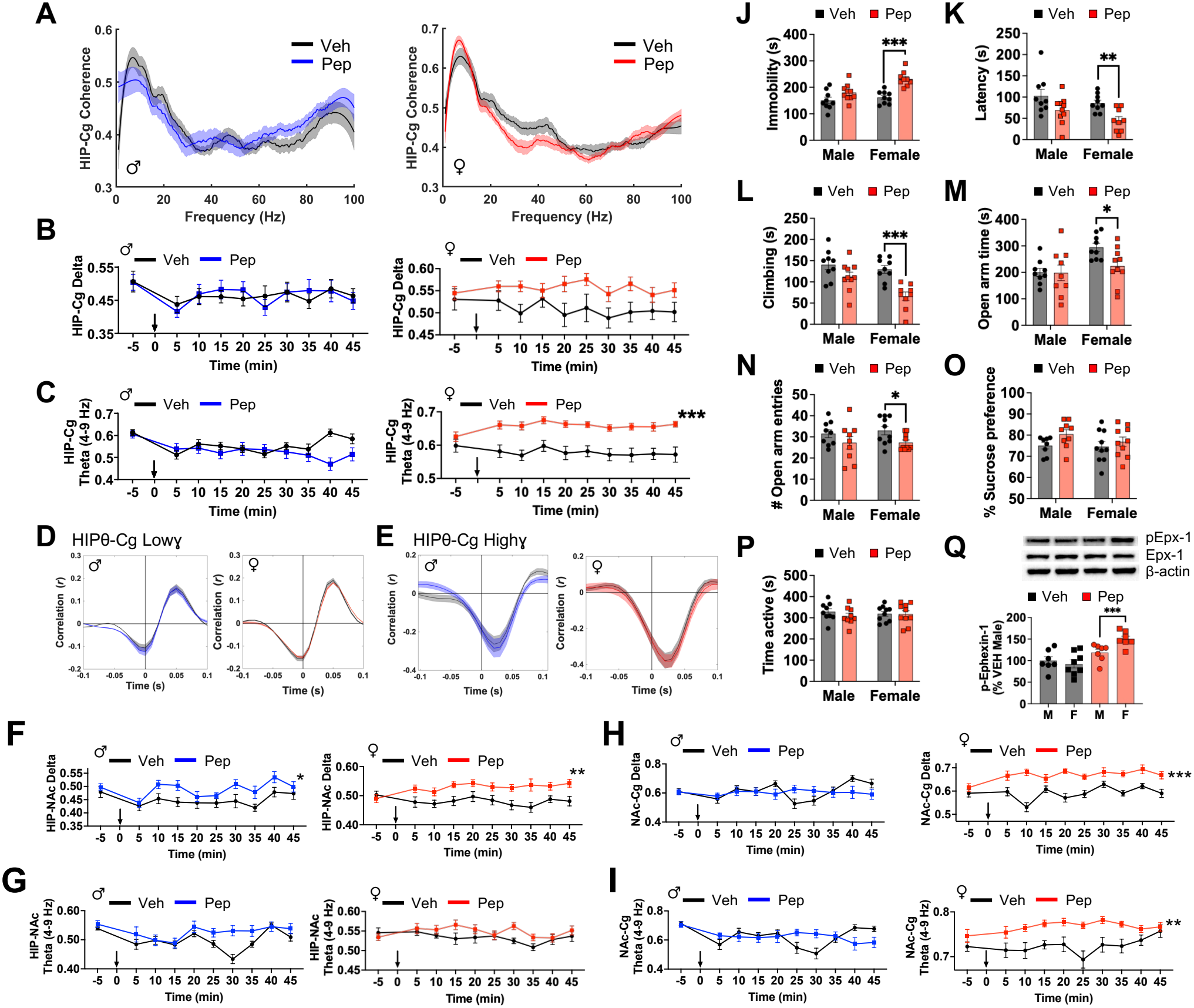
Effect of PFC EphA2R activation on oscillatory coherence and depression- and anxiety-like behaviours in rats. (A) Frequency-dependent changes in HIP-Cg coherence in males (left panel) and females (right panel) following vehicle (Veh) or intra-PFC peptide (Pep) treatment. (B, C) Time courses of HIP-Cg coherence across delta and theta (4-9 Hz) frequencies. (D, E) Cross-correlation analyses of HIP theta activity with Cg low- and high-gamma activity. (F, G) Time courses of HIP-NAc coherence across delta and theta frequencies, respectively. (H, I) Time courses of NAc-Cg coherence across delta and theta frequencies, respectively. Male (left panels) and female (right panels) rats are shown separately. (J-L) Female-specific effects in the FST on immobility, latency to immobility, and climbing behaviour. (M, N) Female but not male rats showed heightened anxiety-like behaviour in the EPM. (O, P) No sex or peptide effects in the SPT or on locomotor activity. (Q) PFC ephexin-1 phosphorylation was elevated in female but not male rats following treatment. Arrows indicate time of peptide or vehicle administration. Spectra are represented as means with jackknife estimates of the SEM shown as the shaded areas. Quantified data are expressed as means ± SEM. *p<0.05, **p<0.01, ***p<0.001 indicates a significant Treatment effect, linear mixed model (time courses), or Tukey or Games-Howell post-hoc for all other data.

Representative HIP-NAc coherence and NAc-Cg coherence spectra at 15 min post-peptide administration are shown in Figures S4A and S5A respectively. A significant upregulation in HIP-NAc delta coherence was observed in both male (*F*(1,34) = 6.1, p = 0.018) and female rats (*F*(1,38) = 8.6, p = 0.006) following peptide treatment (Fig. 2F), with no changes in HIP-NAc theta coherence (Fig. 2G). In the beta (*F*(1,34) = 7.6, p = 0.009) and low gamma frequencies (*F*(1,34) = 6.7, p = 0.014) HIP-NAc coherence was elevated in the male rats only (Fig. S4B, C) with no changes seen for either sex in high gamma coherence (Fig. S4D). With respect to NAc-Cg coherence, the male animals showed no changes in response to PFC EphA2R activation (Fig. 2H, I and Fig. S5). The females, however, demonstrated an overall elevation in NAc-Cg coherence across all frequencies (delta: (*F*(1,37) = 26.9, p < 0.001; theta: (*F*(1,38) = 8.9, p = 0.005; beta: (*F*(1,37) = 11.2, p = 0.002; low gamma: (*F*(1,38) = 4.5, p = 0.04; high gamma: (*F*(1,38) = 8.5, p = 0.006) (Fig. 2H, I and Fig. S5). Unlike the other frequencies, alterations in NAc-Cg coherence in the theta frequency was transient, normalizing by the end of the 45 min testing period (Fig. 2I).

### EphA2R agonism in the PFC induces despair- and anxiety-like behaviours in female, but not male, rats

The effects of PFC EphA2R activation on depression- and anxiety-like behaviours were tested in the FST, EPM and SPT 15 min post-infusion (Fig. 2J-O). Only female animals displayed significantly increased immobility time (*t*17 = -5.7, p < 0.001) (Fig. 2J) and reduced latency to immobility (*t*17 = 3.6, p = 0.002) (Fig. 2K) in the FST following peptide administration. Climbing behaviour was also reduced in the female animals only (*t*17 = 15.9, p < 0.001) (Fig. 2L). Similarly, in the EPM, only females exhibited a significant reduction in time spent in the open arms (*t*17 = 2.56, p = 0.02) (Fig. 2M) and the number of open arm entries (*t*18 = 2.438, P= 0.028) (Fig. 2N) post-infusion. Intra-PFC peptide administration did not alter behaviour in the SPT for either sex (Fig. 2O). Additionally, no significant change in time spent active was observed in either sex post-infusion (Fig. 2P), indicating that the behavioural effects observed in female animals in the FST and EPM were not the result of altered locomotor activity. In females, estrous cycling did not influence any behavioural output (Fig. S1A-D).

Immediately following the last behavioural test (75 min post-infusion), the PFC was extracted. Only female rats infused with the EphA2R peptide showed significantly increased levels of phosphorylated ephexin-1 (p < 0.001) when compared to the vehicle infused females (Fig. 2Q) [Sex x Treatment: *F*(1, 25) = 5.4, p = 0.028]. No significant differences in total ephexin-1 expression were seen in the PFC of either sex or treatment group

### Decreased HIP c-Fos expression in female rats with PFC EphA2R activation

To determine the sex-dependent functional impacts of PFC EphA2R activation in different brain regions, expression of the immediate early gene c-Fos, a marker of neuronal activity, was next evaluated. Representative images from the CA1, CA2 and CA3 regions of the HIP are shown in Figure 3A. Only female rats infused with the βA-WLA-YRPK-bio peptide into the PFC showed significantly decreased c-Fos expression in the CA1 (p < 0.001), CA2 (p = 0.011) and CA3 (p < 0.001) regions of the HIP compared to controls, with Sex x Treatment interactions in all three regions (CA1: *F*(1,20) = 15.7, p = 0.001; CA2: *F*(1,20) = 4.3, p = 0.05; CA3: *F*(1,20) = 14.0, p = 0.001) (Figure 3B-D). Conversely, no differences in c-Fos expression were observed in the dentate gyrus subregion of the HIP, the Cg, or the NAc core or shell, of either sex (Figure 3E-H). To get a better understanding of other brain regions that may be affected by PFC peptide administration, c-Fos levels were also evaluated in the basolateral amygdala (BLA), medial thalamus, and lateral habenula. In the amygdala and medial thalamus, following peptide treatment, only female rats showed alterations in c-Fos expression (Sex x Treatment, BLA: *F*(1,20) = 10.2, p = 0.004; thalamus: *F*(1,20) = 8.3, p = 0.009). In the BLA, the peptide elevated c-Fos levels (p = 0.002) (Fig. 3I) whereas in the thalamus c-Fos levels were reduced with peptide treatment selectively in the females (p = 0.003) (Fig. 3J). In the lateral habenula, only males showed an elevation in c-Fos following PFC EphA2R activation (p = 0.034) (Fig. 3K), with no changes seen in the females.

**Figure 3.**
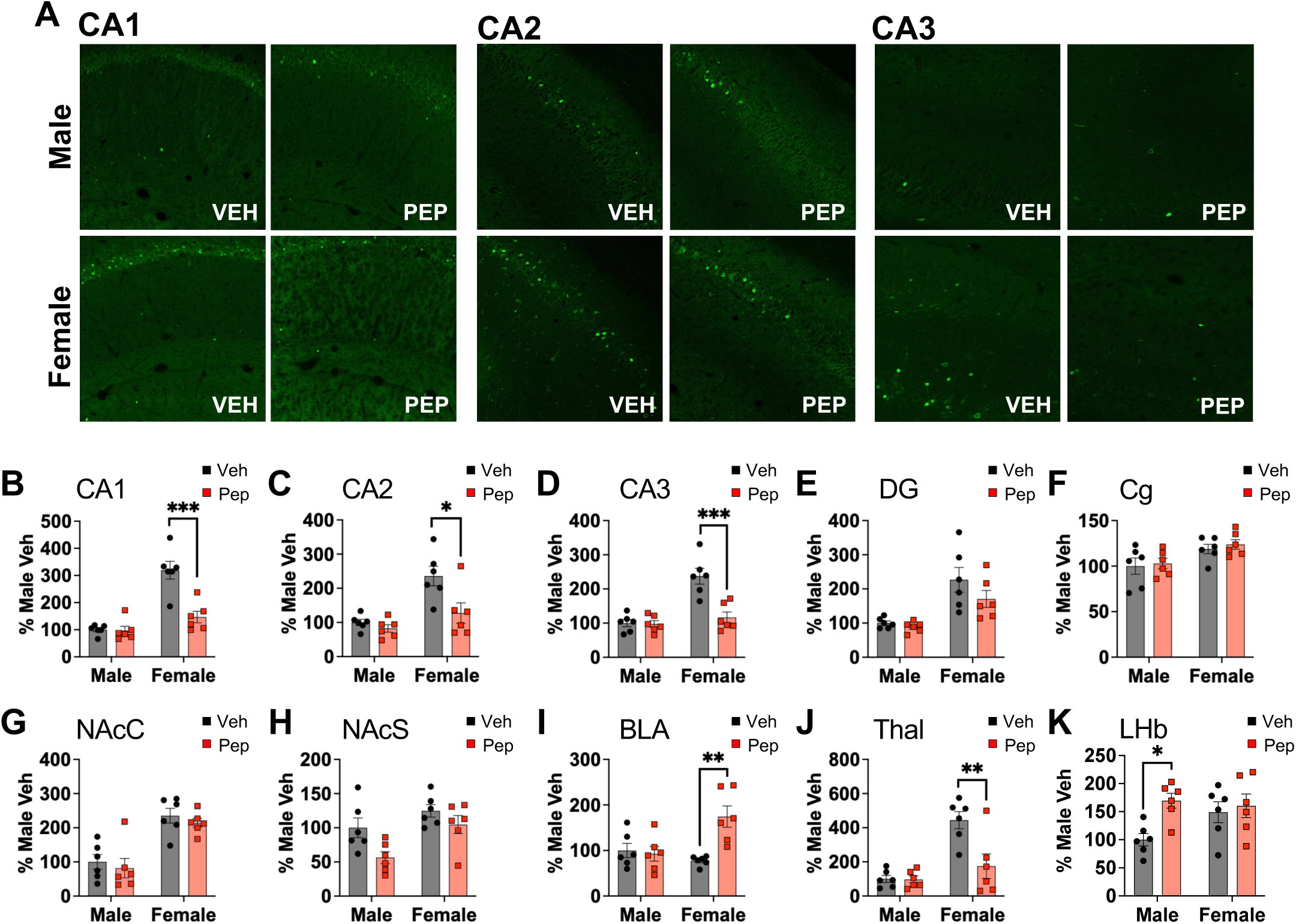
Effect of PFC EphA2R activation on c-Fos expression in male and female rats. (A) Representative c-Fos immunofluorescence images in HIP CA1, CA2, and CA3 subfields from male (top panels) and female (bottom panels) rats treated with intra-PFC vehicle (Veh) or peptide (Pep). (B-D) Female-specific reduction in c-Fos-positive cells in CA1, CA2, and CA3 regions of the HIP following peptide treatment. (E-H) No effect of peptide administration on c-Fos expression in the dentate gyrus (DG), Cg, NAc core (NAcC) and shell (NAcS). (I) EphA2R activation increased c-Fos expression in the basolateral amygdala (BLA) of female rats. (J) Peptide treatment suppressed c-Fos in the thalamus (Thal) of females only. (K) Peptide-induced increase in c-Fos in the lateral habenula (LHb) of male rats only. Cell counts are displayed relative to the male vehicle group and expressed as mean ± SEM. An ANOVA followed by Tukey or Games-Howell post-hoc was performed for all data, however, for clarity only significant within-sex changes are identified. *p<0.05, **p<0.01, ***p<0.001 compared to vehicle-treated rats of the same sex.

### PFC EphA2R activation increased HIP inflammatory gene expression in female rats

The female-specific alterations in HIP spectral power and the reduction in c-Fos levels across CA1-CA3 subfields of the HIP indicated that PFC EphA2R activation acutely alters hippocampal neuronal activity in a sex-dependent manner. We next asked whether this is accompanied by broader sex-dependent transcriptomic changes in HIP tissue. To address this, we performed bulk RNA-seq on male and female dorsal HIP tissue collected 75 minutes post-infusion of the βA-WLA-YRPK-bio peptide or vehicle control. Hierarchical clustering of genes with nominally significant sex, treatment, or interaction effects organized them into four expression clusters (Fig. 4A). Two clusters represented constitutive sex differences independent of treatment. The male-enriched cluster included interferon-responsive and guanylate-binding protein family genes (*Gbp4*, *Gbp5*, *Gbp7*, *Ifi35*); the female-enriched cluster contained genes involved in sphingolipid metabolism (*Acer2*), Wnt signaling (*Wnt2b*), cell cycle regulation (*Cdkn1a*), and glycosylation (*Glycam1*). Two additional clusters captured genes with opposing peptide responses between sexes. One cluster included genes downregulated by peptide in males but upregulated in females (*Clic3*, *Nudt17*, *Cd300a*, *Fxyd7*), while the other contained genes upregulated by peptide in males but downregulated in females. This latter cluster included extracellular matrix components such as laminins (*Lama3*, *Lama5*, *Lamb3*), tenascin C (*Tnc*), and fibulin-7 (*Fbln7*), as well as several cilia-associated genes.

**Figure 4.**
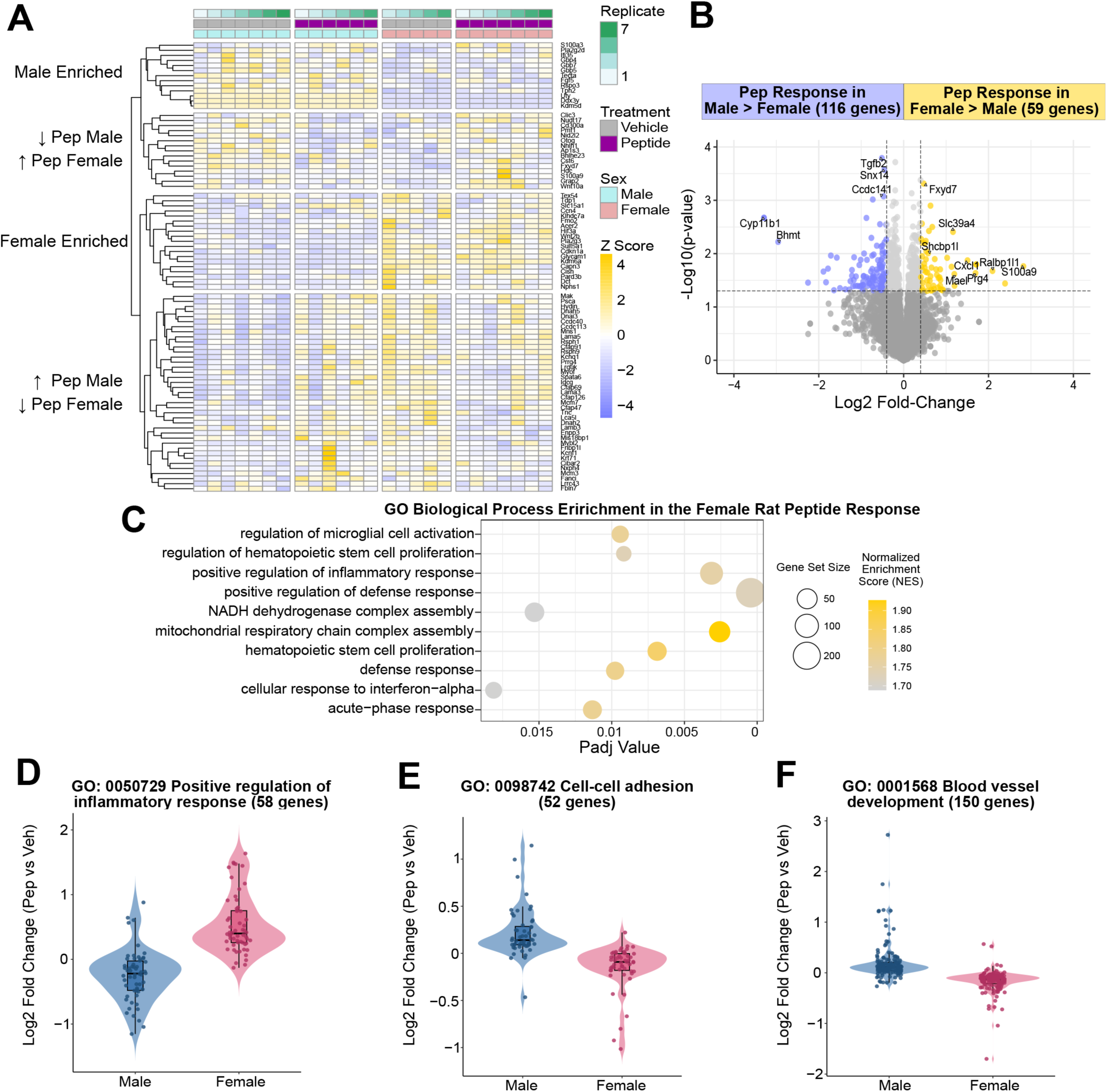
Sex-dependent alterations in HIP transcriptional responses following PFC EphA2R activation. (A) Heatmap and hierarchical clustering of dorsal HIP genes showing peptide (Pep)-associated expression patterns in male and female rats. (B) Volcano plot showing sex-by-treatment interaction effects on gene expression, with genes exhibiting greater peptide-associated responses in males or females highlighted. (C) Gene Ontology (GO) biological-process enrichment for selected transcriptional responses identifying candidate biological processes associated with acute EphA2R activation. Bubble size represents the number of candidate genes contributing to each term, whereas bubble color indicates enrichment significance (−log10 p-value). (D-F) Distributions of peptide-associated log₂ fold changes for genes annotated to inflammatory response, cell-cell adhesion, and blood vessel development, respectively, and shown separately by sex.

We next focused specifically on the Sex x Treatment interaction effects to identify genes whose response to the EphA2 peptide differed between males and females (Fig. 4B). Given the acute nature of the manipulation and the whole-tissue resolution, an effect size threshold of absolute log2FC > 0.415 was selected to capture any genes with a 33% increase or decrease in expression. 116 genes showed a greater peptide response in males relative to females and 59 genes showed a greater response in females (p < 0.05). Several immune-associated genes displayed large effect sizes in the female direction, including *S100a9* (log2FC = +2.82, p = 1.73 × 10⁻²), *Cxcl1* (log2FC = +2.34, p = 4.40 × 10⁻²), and *Prg4* (log2FC = +1.69, p = 2.32 × 10⁻²). It should be noted that no individual genes survived Benjamini-Hochberg correction for multiple testing. We therefore used gene set enrichment analysis (GSEA) to determine whether the individually modest effects converged on coherent biological processes.

GSEA of the ranked Sex x Treatment interaction effect sizes identified multiple biological process terms significantly enriched in the female-biased direction (Fig. 4C). The most enriched terms included mitochondrial respiratory chain complex assembly (NES = 1.93, padj = 0.001) and positive regulation of defense response (NES = 1.72, padj < 0.001). Additional terms encompassed innate immune and inflammatory pathways, including positive regulation of inflammatory response (NES = 1.76, padj = 0.004), regulation of microglial cell activation (NES = 1.78, padj = 0.006), acute-phase response (NES = 1.79, padj = 0.009), and cellular response to interferon-alpha (NES = 1.70, padj = 0.015). Terms related to mitochondrial electron transport chain biogenesis were also enriched, including NADH dehydrogenase complex assembly (NES = 1.70, padj = 0.017). This collection of enriched gene ontology terms raises the possibility that the female HIP mounts a coordinated neuroimmune and metabolic transcriptional response to acute EphA2R engagement in the PFC that is absent or attenuated in males.

We visualized the per-gene Log2FC distributions (peptide vs. vehicle) separately by sex for selected GO terms (Fig. 4D-F). For genes annotated to positive regulation of inflammatory response (58 expressed genes), the female distribution was shifted towards positive fold changes whereas the male distribution was centered near zero or slightly negative (Fig. 4D; p = 8.05 x 10^-16^ Wilcoxon test), consistent with the GSEA result and with a female-selective activation of pro-inflammatory transcription. Two representative male-enriched terms showed the inverse pattern: genes associated with cell-cell adhesion (52 expressed genes; Fig. 4E; p = 9.97 x 10^-15^ Wilcoxon test) and blood vessel development (150 expressed genes; Fig. 4F; p = 2.20 x 10^-16^ Wilcoxon test) both displayed a positive Log2FC shift in males relative to females. Taken together, these data indicate that a single bilateral intra-PFC infusion of EphA2R peptide elicits coherent pathway-level sexually dimorphic transcriptomic changes in the dorsal hippocampus within 75 minutes. However, the acute individual gene level effects were modest, which is consistent with transcriptional changes occurring within specific cell populations whose signals are diluted in whole-tissue RNA-seq.

### Eph-ephrin related gene expression alterations in major depressive disorder (MDD)

To investigate whether the candidate genes were associated with transcriptional alterations in MDD, we examined a previously published human *post-mortem* transcriptomic dataset across six brain regions. Differential expression, GO enrichment analysis, and GSEA were performed to identify candidate genes associated with disease-related transcriptional programs and biological pathways.

Among the 20 candidate genes examined, 15 genes were differentially expressed (nominal p < 0.1) in at least one brain region and sex comparison (Supplementary Table 1). These included *Akt3, Rhog, Cdc42, Akt1, Efna3, Ngef, Ctnnb1, Efna5, Cldn5, Epha4, Ephb2, Rac1, Rhoa, Arhgef16, and Gsk3a*. Among these, *Akt3* exhibited the broadest pattern of differential expression, being altered in anterior insula (ANTINS) in females, orbitofrontal cortex (BA11) in males, dorsal frontal and dorsolateral prefrontal cortex (BA89) in males and females, and nucleus accumbens (NAC) in females. In contrast, some candidate genes showed no evidence of differential expression across any of the analyzed conditions, including *Akt2, Cldn4, Efna1, Epha2*, and *Gsk3b*.

To evaluate the biological functions associated with the candidate genes in the context of MDD, we identified enriched GO terms that contained at least one candidate (Fig. 5A-C). Consistent with their established biological roles, the enriched terms were predominantly related to intracellular signaling, cytoskeletal organization, cell adhesion, and neuronal communication. The genes most frequently represented across enriched annotations were *Cdc42, Akt3, Akt1, Ephb2, Epha4, Ctnnb1*, and *Rhoa*, highlighting a convergence on Eph/ephrin, Rho GTPase, and AKT signaling pathways. Additional enrichment was observed for processes associated with synaptic function, cellular morphogenesis, and regulation of signal transduction, supporting a role for these candidate genes in pathways relevant to neural plasticity and psychiatric disease (Fig. 5A-C; Supplementary Table 2).

**Figure 5.**
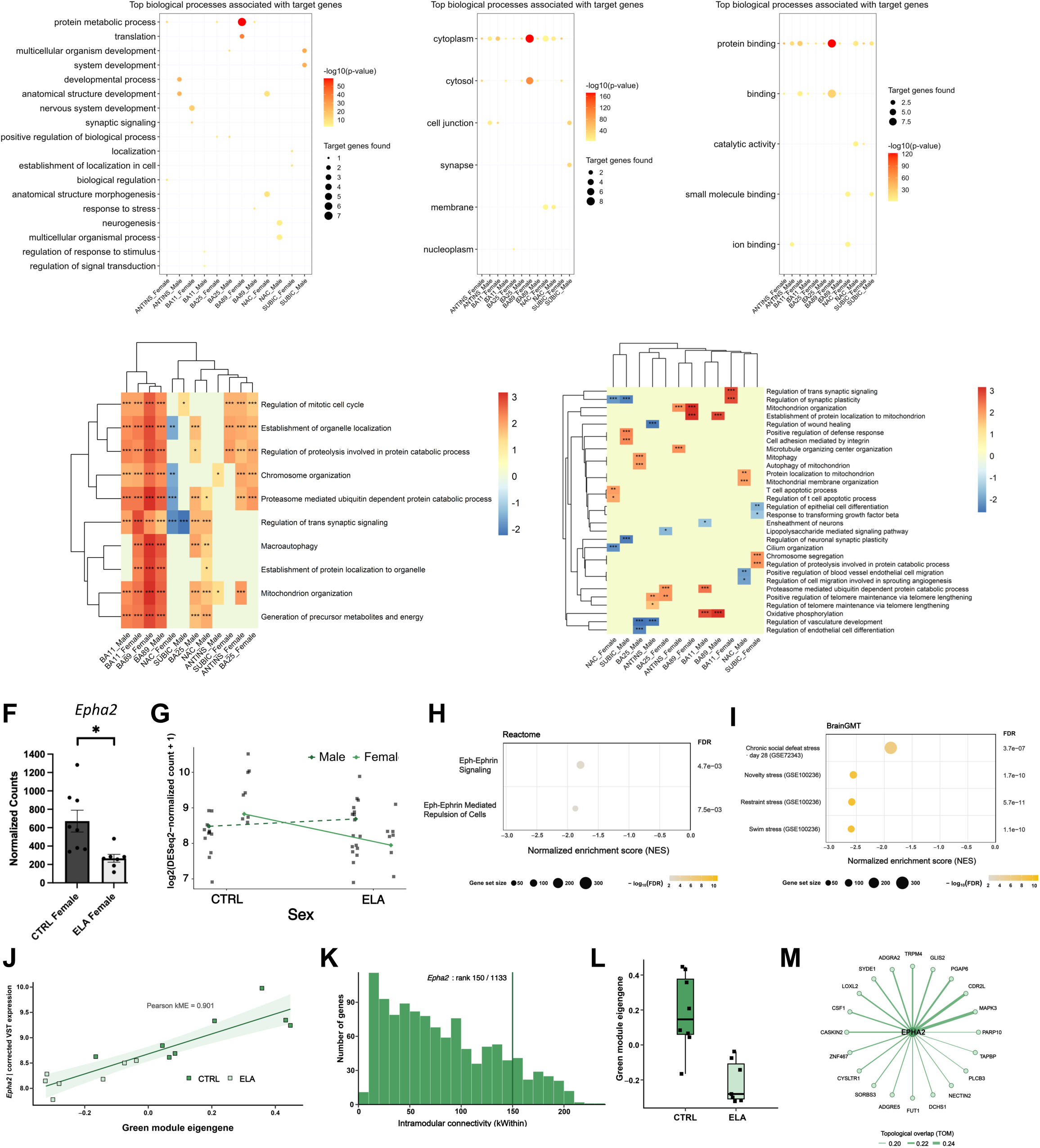
Functional enrichment analyses and *Epha2*-associated transcriptional networks in post-mortem tissue from individuals with MDD. (A-C) Gene Ontology enrichment analyses showing the most significant Biological Process (BP), Cellular Component (CC), and Molecular Function (MF) terms, respectively, containing at least one candidate gene. Bubble size represents the number of candidate genes contributing to each term, whereas bubble color indicates enrichment significance (−log10 p-value). (D) Heatmap showing the ten highest-ranked Gene Set Enrichment Analysis (GSEA) pathways across all brain regions and sex comparisons. Cell color represents the normalized enrichment score (NES), with positive values indicating enrichment among upregulated genes and negative values indicating enrichment among downregulated genes. Asterisks represent statistical significance. (E) Heatmap displaying the most strongly enriched positively and negatively regulated pathways identified by GSEA for each brain region and sex comparison. Colors represent normalized enrichment scores (NES), with red indicating enrichment among upregulated genes and blue indicating enrichment among downregulated genes. Asterisks represent adjusted significance levels. (F) *Epha2* expression in microvessel-enriched vmPFC tissue from female control donors and female donors with MDD and a history of ELA. Data are expressed as means ± SEM. *p<0.05. (G) Sex-by-ELA interaction in *Epha2* expression in the human NVU. Black squares show individual log₂(DESeq2-normalised counts + 1). The female-minus-male ELA-associated effect was −1.09 log₂FC (95% Wald CI, −1.71 to −0.47; BH-FDR = 0.030). (H) GSEA of Reactome pathways showing negative enrichment of Eph/ephrin-mediated cell repulsion and Eph/ephrin signalling in female ELA-associated vmPFC microvessels. (I) GSEA of Brain.GMT gene sets showing negative enrichment of stress-associated transcriptional signatures in female ELA-associated vmPFC microvessels. Bubble size represents the number of leading-edge genes. (J) Relationship between *Epha2* expression and the green module eigengene across female vmPFC NVU samples. CTRL and ELA subjects are distinguished by darker and lighter green squares, respectively. The fitted regression line and 95% confidence interval are shown. *Epha2* exhibited a strong positive module membership correlation (kME = 0.901). (K) Distribution of intramodular connectivity (kWithin) across the 1,133 genes assigned to the green module. The vertical line indicates *Epha2*, which ranked 150th for connectivity. (L) Distribution of the green module eigengene in CTRL (n = 8) and ELA (n = 7) females. (M) *Epha2*-centred network visualisation showing the 20 green module genes with the highest topological overlap with *Epha2*. Edge widths represent relative topological overlap, calculated using the entire original signed WGCNA network. Network connections represent co-expression-based topological similarity.

Finally, to complement the GO analyses, we performed GSEA and identified significantly enriched pathways whose leading-edge subsets contained at least one candidate gene (Fig. 5D-E). Across brain regions and sex comparisons, numerous enriched pathways were associated with the candidate genes, indicating that these genes contribute to broader transcriptional programs beyond their individual differential expression patterns. Candidate genes most frequently represented within leading-edge subsets included *Akt1* (1207 pathways), *Rhoa* (684), *Ctnnb1* (653), *Rac1* (516), *Ephb2* (381), *Epha4* (328), and *Cdc42* (239) (Supplementary Table 3), highlighting a convergence on signaling networks involved in cellular organization, signal transduction, and neuronal plasticity. *Epha2* was represented in 138 pathways. The most significantly enriched pathways included mitochondrial organization, chromosome organization, regulation of DNA metabolic processes, organelle fission, and regulation of mitotic cell cycle in ANTINS females, whereas pathways associated with neuronal signaling, cell adhesion, cytoskeletal organization, and intracellular signal transduction were recurrently represented across multiple brain regions (Fig. 5D; Supplementary Table 4). Region-specific enrichment patterns are shown in Fig. 5E, highlighting distinct pathway signatures across brain regions and sex comparisons. Together, these findings suggest that the candidate genes converge on coordinated molecular pathways involved in cellular signaling, neuronal plasticity, and cytoskeletal regulation that are altered across multiple corticolimbic regions in MDD.

### *Epha2* is downregulated in the vmPFC NVU in females with MDD and a history of early life abuse (ELA)

Bulk RNA-seq did not demonstrate significant alterations in *Epha2* expression in men or women that had MDD. Given the enrichment of the EphA2R in endothelial cells of the vasculature, and the enrichment of immune and vascular-associated gene programs among the sexually dimorphic rat HIP transcripts, we next asked whether EphA2R signaling in vmPFC was itself altered in the neurovasculature in a human context relevant to sex-biased MDD. We leveraged an existing human post-mortem brain microvessel-enriched RNA-seq dataset that stratifies suicide donor tissue by history of ELA ^40^. In the vmPFC NVU, *Epha2* was significantly downregulated in female depressed suicides with ELA compared to female controls (log2FC = −0.923, p = 5.73×10⁻⁴, FDR-adjusted p = 0.020; Fig. 5F). Pooled DESeq2 analysis identified a significant sex-by-ELA interaction for *Epha2* (female-minus-male log₂FC = −1.09; 95% Wald CI, −1.71 to −0.47; p-value = 0.000562; BH-FDR = 0.030; Fig. 5G). The estimated ELA-associated effect was negative in females (log₂FC = −0.88) but positive in males (+0.21). The interaction was also significant by DESeq2 likelihood-ratio testing (p-value = 0.000947; FDR = 0.039).

### Eph/ephrin signaling gene sets are negatively enriched in female ELA-associated vmPFC microvessels

To place *Epha2* downregulation in a pathway context, we performed GSEA using the log₂FC-ranked DEG list to test Reactome pathways and a curated brain-relevant gene-set compendium (Brain.GMT^42^). Eph/ephrin-related Reactome pathways were negatively enriched in ELA vmPFC, specifically Eph-ephrin-mediated repulsion of cells (NES = −1.87, padj = 0.00751) and Eph-ephrin signaling (NES = −1.79, padj = 0.00475), with *Epha2* included among the leading-edge genes alongside other Eph receptors/ligands, cytoskeletal remodeling, and endocytic trafficking components (Fig. 5H). Using the curated Brain.GMT collection^42^, GSEA highlighted stress-induced transcriptional signatures as some of the most strongly negatively enriched terms in female ELA microvessels (e.g., the GSE72343 chronic social defeat stress susceptibility signature at 28 days, and GSE100236 HIP stress paradigms including novelty, restraint, and swim; NES = −1.88 to −2.59, padj = 3.66×10⁻⁷ to 5.73×10⁻¹¹), and *Epha2* consistently appeared in the leading-edge genes across these sets (Fig. 5I), linking reduced *Epha2* expression to a conserved stress-responsive gene program captured by curated brain datasets.

### *Epha2* exhibits high module membership and connectivity within an ELA-associated endothelial co-expression network

Building on the previously published WGCNA of the same female NVU cohort⁴¹, we focused on a green co-expression module previously found to be significantly associated with ELA in female vmPFC microvessels and enriched for endothelial-associated genes and *Vegfa/Vegfr2* signalling⁴¹. Importantly, *Epha2* was identified within this green module. In addition to *Epha2*, the green module also contained two other EPH receptors (*Ephb4* and *Ephb6*) and two ephrin ligands (*Efnb11* and *Efna4*), indicating that several components of Eph/ephrin signalling were represented within this ELA-associated co-expression module. We therefore examined module membership, intramodular connectivity and closest network neighbours of *Epha2* to better understand its relationship with the broader transcriptional network. *Epha2* showed a strong positive correlation with the green module eigengene (kME = 0.901), ranking 138th of 1,133 genes by absolute module membership (top 12.2%), indicating that *Epha2* expression closely follows the overall expression pattern of the module (Fig. 5J). The strong correlation between *Epha2* expression and the green module eigengene was evident across individual female samples (Fig. 5J). *Epha2* also showed high intramodular connectivity (kWithin = 151.01), ranking 150th of 1,133 genes (top 13.2%), establishing it as one of the more highly connected genes within the module (Fig. 5K). Comparison of the module eigengene between groups also showed the previously reported pattern of lower values in ELA subjects than controls (Fig. 5L). To further characterise *Epha2’s* network neighbourhood, we calculated its topological overlap with other genes in the green module. Unlike a simple correlation between two genes, topological overlap also considers the extent to which they share connections with other genes in the network. We retained the full original WGCNA network for this analysis, allowing connections through genes outside the green module to contribute to these estimates. The strongest associations were observed with *Mapk3* (TOM = 0.241), *Cdr2L* (0.235), *Pgap6* (0.220), *Glis2* (0.214) and *Trpm4* (0.214). Other highly ranked neighbours included *Adgra2*, *Syde1*, *Lokl2*, *Csf1* and *Caskin2* (Fig. 5M). A number of these genes are functionally pertinent: receptor *Adgra2 (Gpr124)* is implicated in WNT7A/WNT7B-β-catenin signalling in CNS endothelial cells ^43^; *Mapk3* (*Erk1*), the strongest network neighbour, has established connections to EPH receptor signalling ^44^; and experimental evidence suggests *Trpm4*, a calcium-activated non-selective cation channel, is associated with blood-brain barrier disruption and neuroinflammatory responses ^45^.

## DISCUSSION

In this study the acute activation of the EphA2R in PFC of rats produced behavioural, oscillatory, and transcriptional responses that showed a significant female bias. In females, EphA2R activation induced depression- and anxiety-related behavioural changes, suppressed HIP theta power, reduced HIP c-Fos expression, and the enrichment of HIP gene sets related to inflammatory and mitochondrial processes. Analysis of human post-mortem data further showed reduced *Epha2* expression, altered Eph-ephrin-associated pathways, and changes in an ELA-associated endothelial co-expression network in microvessel-enriched vmPFC tissue from females with MDD and a history of ELA. Together, these findings identify EphA2R signalling as a candidate regulator of sex-dependent behavioural and neurobiological responses linked to stress and depression, while highlighting the need for future work to establish the cellular and causal mechanisms involved.

Acute PFC EphA2R activation induced pro-depressive and anxiety-like behaviours selectively in female rats, without detectable changes in locomotor activity, indicating that these effects were not attributable to general motor suppression. However, the absence of an anhedonia-like response in the SPT indicates that EphA2R activation did not produce a uniform depression-like phenotype across all behavioural measures. Although these findings may suggest that EphA2Rs preferentially influence behavioural responses associated with stress coping and anxiety-like behaviour, further behavioural testing, including studies on the role of the EphA2R in regulating reward-related behaviour would be required. Nonetheless, the sex-specificity of these behavioural effects, along with the associated sex-specific gene expression changes may be particularly important given the established role of biological sex in stress responsivity and depression vulnerability. Given the established sex differences in stress responses ^46–49^ and depression vulnerability ^50–52^, determining whether EphA2R activity contributes to these differences could have important therapeutic implications. In addition, given the absence of significant behavioural associations with estrous stage, hormones may not necessarily be a driving mechanism in our observed effects. It is important to highlight that the animal research was conducted in naïve, non-stressed rats and therefore the interplay between stress, EphA2R activity, depression, and anxiety remains to be determined.

PFC EphA2R activation altered the functional activity of corticolimbic networks implicated in stress responses and depression-related behaviours ^16,20,53^. Given the established roles of Eph/ephrin signalling in synaptic function and plasticity ^3,6^, altered EphA2R signalling could potentially influence these networks through changes in synaptic activity, intracellular pathways regulating neuronal structure and function, or even changes within the vasculature. In female rats, EphA2R activation altered HIP power across multiple frequency bands, including elevations in delta power and reductions in theta power. These findings are similar to those reported by Thériault et al. ^20^, who demonstrated in rats that susceptibility to chronic unpredictable stress was accompanied by the same low frequency alterations in females only. Female rats also selectively exhibited elevations in NAc-Cg coherence across all frequencies, a circuit that has been previously linked to depression ^54^. Together these findings raise the possibility that EphA2R signalling may influence neuronal dynamics that are also altered in the context of stress-related sex-dependent vulnerability. However, whether these findings reflect a shared or causal mechanism remains unknown and any relationship between EphA2R signalling and stress-associated network function is likely much more complex than a simple recapitulation of the stress-susceptible phenotype. The regional differences in c-Fos expression in females, namely reduced HIP labelling alongside elevated BLA labelling, further indicate that EphA2R activation does not produce a uniform change across limbic regions. Rather, receptor activation may differentially affect activity-related responses in interconnected regions involved in emotional and stress-related processing.

PFC EphA2R activation elicited rapid transcriptional changes in the HIP of female rats that were associated with inflammatory and innate immune processes. Pathways involved in mitochondrial organization, including NADH complex assembly, were also enriched, demonstrating that acute EphA2R activation engages coordinated neuroimmune and metabolic responses in females. These findings are consistent with prior evidence implicating EphA2R signalling in inflammatory processes ^8^, particularly in endothelial cells where EphA2R expression is enriched ^8,10,11^. However, whether the transcriptional changes observed herein reflect neuronal, glial, vascular, or mixed cellular responses has yet to be determined. Neuroimmune signalling has also been associated with depression, with evidence demonstrating that inflammatory mediators can influence neurotransmission, hypothalamic-pituitary-adrenal axis activity, and adult HIP neurogenesis ^55,56^. Clinical and preclinical studies have also linked altered mitochondrial pathways with depression, and it has been suggested that mitochondrial stress and neuroinflammatory signalling may contribute to impaired neuronal plasticity and stress-related pathology ^57–59^.

Analysis of previously published postmortem bulk-tissue data from individuals with depression identified candidate genes involved in Eph/ephrin signalling, AKT pathways, cytoskeletal regulation, and intracellular signal transduction. *Epha2* was not differentially expressed in the bulk-tissue dataset. However, given its enrichment in the microvasculature and relatively low expression elsewhere in the brain, expression changes may not have been readily detectable using bulk-tissue analysis. Indeed, further analysis of microvessel-enriched vmPFC tissue identified reduced *Epha2* expression in female donors with MDD and a history of ELA. Eph/ephrin-related pathways were also negatively enriched in the microvasculature, and *Epha2* contributed to the leading-edge genes associated with these pathways. These observations are consistent with past research demonstrating abnormalities in the vmPFC NVU of female individuals that had MDD and were exposed to ELA ^40^. Although *Epha2* transcript abundance alone does not necessarily correlate with receptor abundance or activation, nor can it be assumed that these changes are causative, these early rodent and human findings provide convergent, preliminary evidence linking EphA2R-related biology to depression-relevant processes. Further analysis of an ELA-associated endothelial co-expression module revealed that *Epha2* was closely associated with the broader transcriptional network, exhibiting strong module membership and relatively high intramodular connectivity. Its network neighbourhood included genes implicated in endothelial signalling and neurovascular function, including *Mapk3*, *Adgra2* and *Trpm4*. These findings suggest that altered *Epha2* expression occurs within a broader coordinated molecular network associated with ELA, rather than as an isolated transcriptional change. Although co-expression and topological overlap do not establish direct molecular interactions or regulatory relationships, they provide additional context for considering how *EphA2*-related biology may intersect with neurovascular processes implicated in depression.

There are limitations in the present study and future directions that should be considered when interpreting these findings. Here, we used acute peptide infusion and demonstrated rapid effects of EphA2R activation. However, the consequences of chronic receptor activation remain unknown, as does whether endogenous EphA2R expression or signalling is altered by chronic stress, or whether inhibiting the receptor would prevent or reverse stress-related phenotypes. Second, there is presently a lack of selective commercially available EphA2R agonists. Although the peptide used in the present study was shown to activate the EphA2R, and not the EphA4 or EphB receptors, the findings cannot exclude any off-target effects. It is also important to recognize that the behavioural assays used here capture only specific dimensions of rodent behaviour that model selected aspects of depression. While the absence of an anhedonia-like effect may suggest that the phenotype is selective, only a single test was used. Additional tests of reward processing, social behaviour, stress resilience, and persistence of behavioural changes would help establish the breadth and duration of EphA2R effects.

This is the first study to demonstrate that PFC EphA2R activation can influence behavioural and neurobiological responses relevant to depression, with a pronounced female bias. These findings therefore suggest a potential role for EphA2R signalling in the known enhanced female vulnerability to depression in the context of stress. The findings implicate changes in corticolimbic network activity and HIP transcriptional programmes in response to EphA2R activation, while human post-mortem analyses identified altered EphA2R-related gene expression in microvessel-enriched vmPFC tissue from females that had MDD and a history of ELA. Future studies should evaluate the cell types involved, temporal dynamics, and causal contributions of EphA2R signalling to stress-related phenotypes. This work will be important for evaluating the relevance of EphA2R signalling and its downstream pathways to sex-dependent vulnerability to depression.

## Acknowledgments

We would like to acknowledge the land in Ontario, Canada, on which this research was performed, the ancestral lands of the Attawandaron people, and the treaty lands and territory of the Mississaugas of the Credit First Nation. We also offer our respect to all of the First Nations, Inuit, and Métis peoples, acknowledging their spirituality, traditional knowledge, and cultural diversity. We offer our gratitude for their environmental stewardship from time immemorial. The work was supported by the Canadian Institutes of Health Research (grant # 486281) to MLP.

## Data Availability

Data and code availability. Gene expression data are publicly available as cited. This paper does not report original code. Any additional information or resources required to reproduce or reanalyze the data reported in this paper is available from the lead contact upon request.

## Declaration of generative AI and AI-assisted technologies in the manuscript preparation process

AI was used to check for errors in the final version of this manuscript.

## Author Contributions

Conceptualization: MLP; investigation: RTK, JDM, ETS, AB, CJN; analysis: RTK, JDM, TCM, AMP, BL, MW, ICT, MLP; writing, RTK, AMP, MW, ICT, MLP; figure generation; RTK, TCM, AMP, MW, ICT, MLP; funding acquisition, NM, MLP; resources, MLP and JL; supervision, MLP.

## Supplementary Information

**Supplementary Figure 1.**
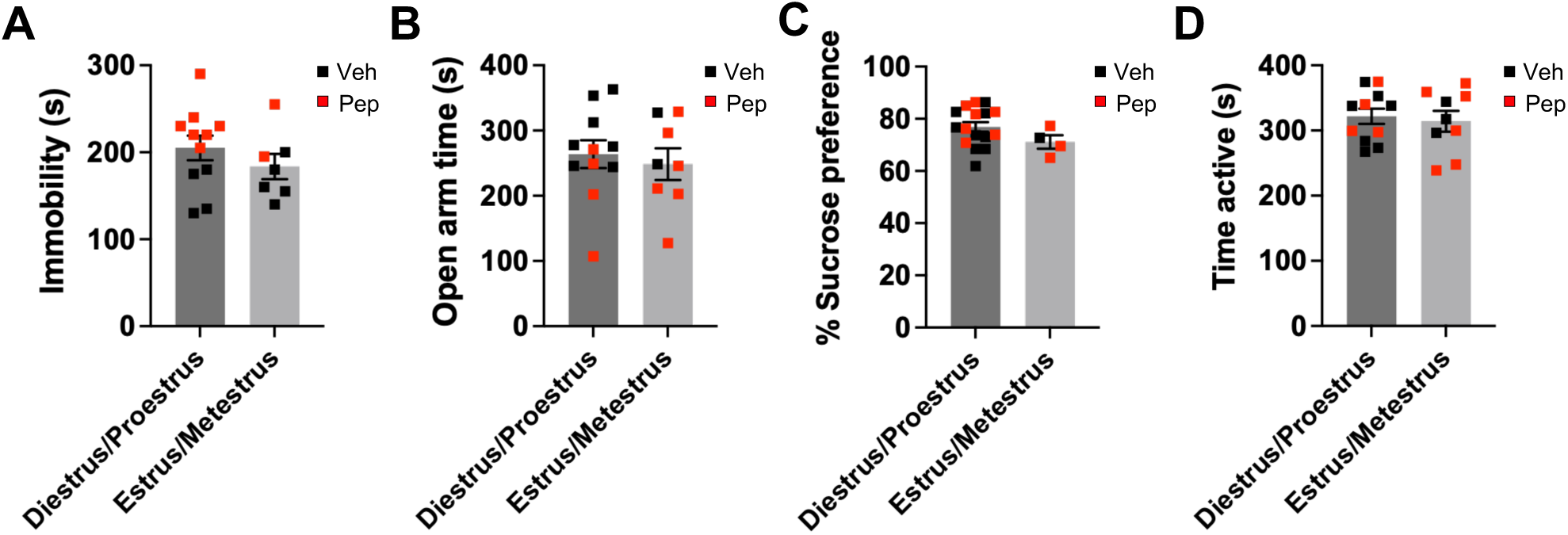
Effect of estrous stage on behaviour in female rats. (A) Estrous stage did not influence immobility time in the FST or (B) open arm time in the EPM independent of whether rats received intra-PFC vehicle (Veh) or peptide (Pep, 5 nmoles/side) treatment. (C) Sucrose preference and (D) activity levels were also unchanged. Data are expressed as mean ± SEM.

**Supplementary Figure 2.**
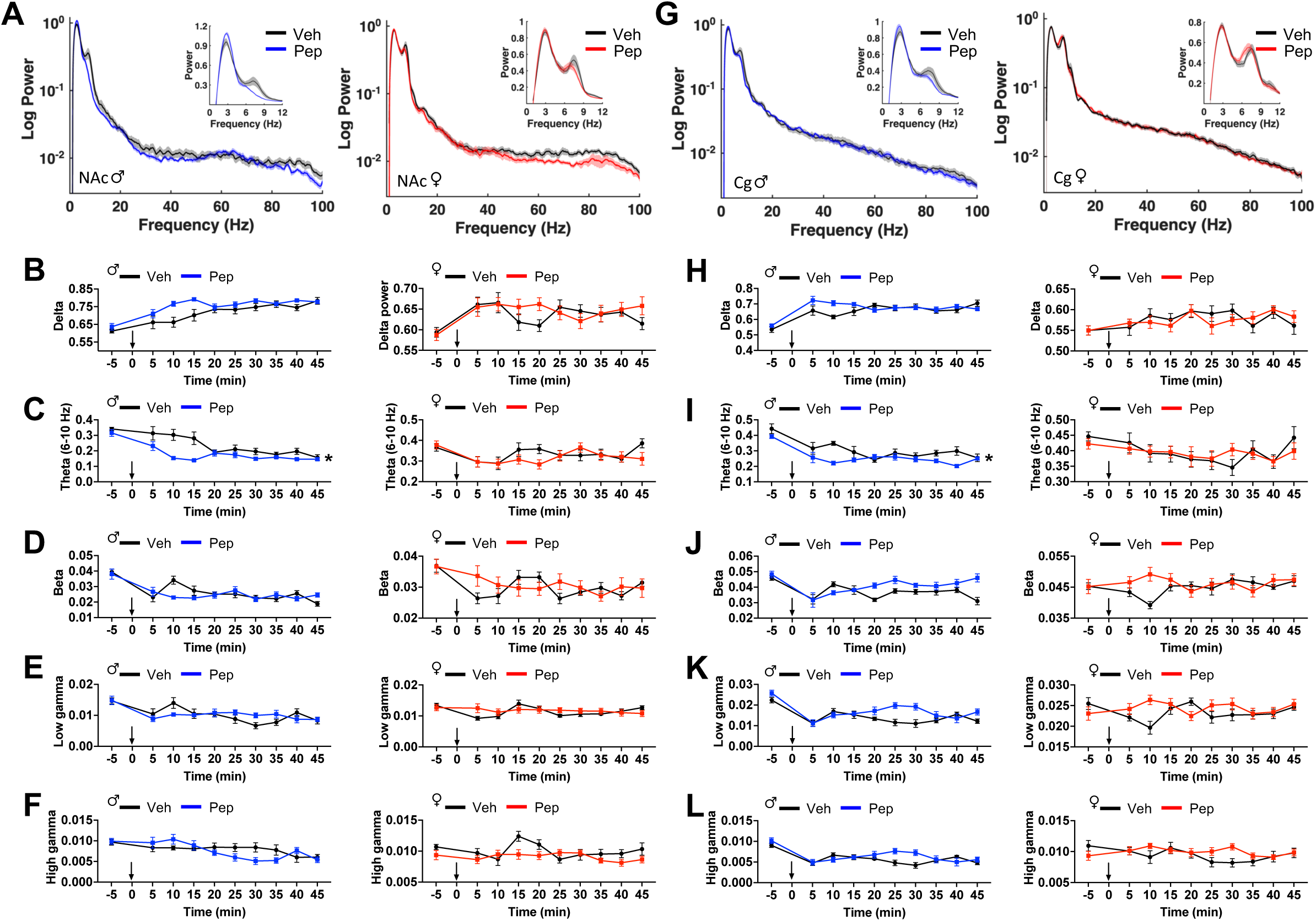
Effect of PFC EphA2R activation on NAc and Cg spectral power. (A) LFP power spectra in male (left panel) and female NAc taken 15 min post intra-PFC vehicle (Veh) or peptide (Pep, 5 nmoles/side) administration. Low frequencies are magnified inset. (B-F) Quantification of delta, theta, beta, low gamma, and high gamma power in males (left panels) and females (right panels) at baseline and 45 min post peptide administration. (G) LFP power spectra in male (left panel) and female Cg taken 15 min post-peptide administration. (H-L) Quantification of power spectra at each frequency at baseline and 45 min post-peptide administration. Arrows depict time of infusion. Spectra are represented as means with jackknife estimates of the SEM shown as the shaded areas. Quantified data are expressed as mean ± SEM.

**Supplementary Figure 3.**
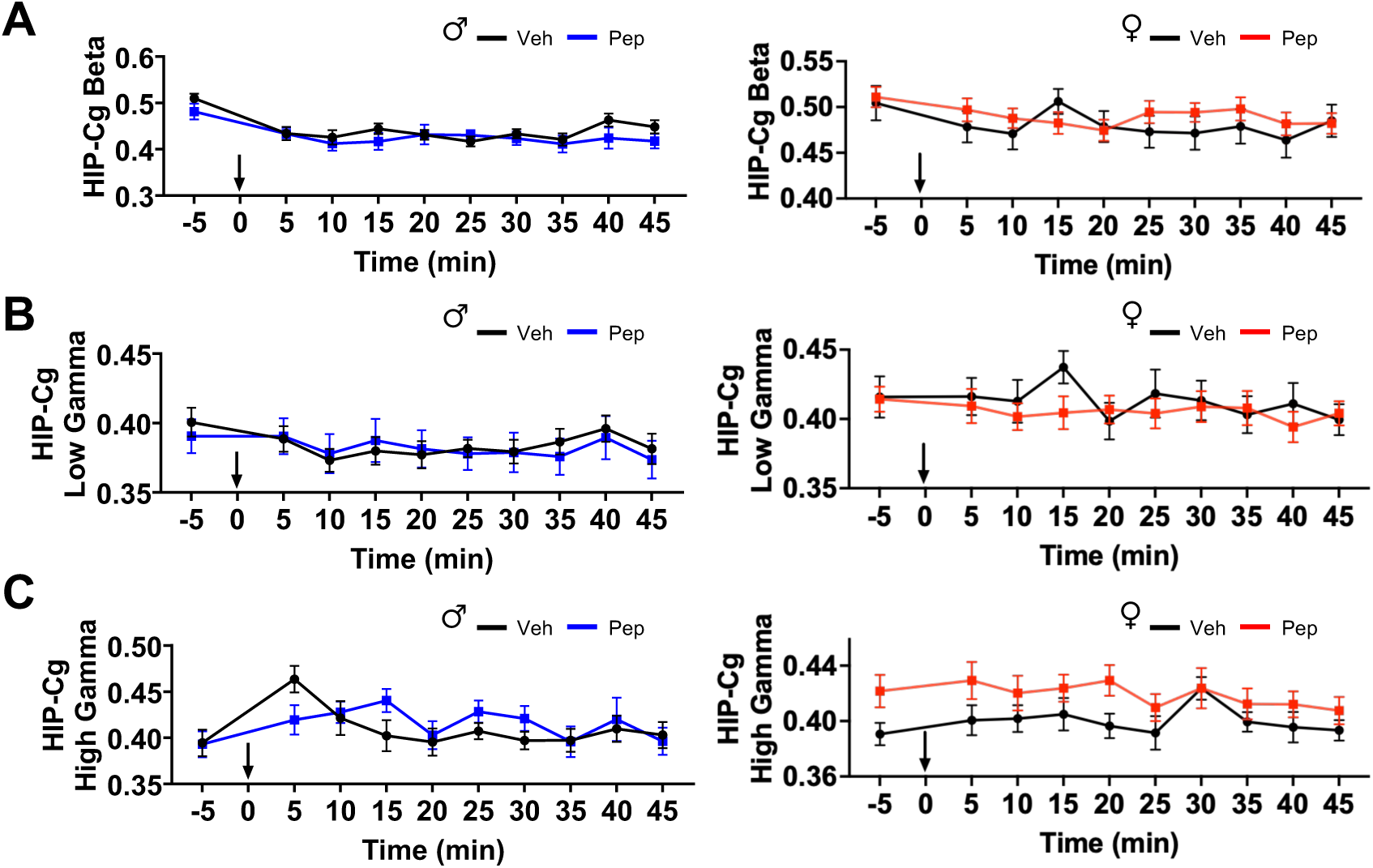
Effect of PFC EphA2R activation on beta and gamma HIP-Cg coherence. Time courses of HIP-Cg coherence following intra-PFC vehicle (Veh) or peptide (Pep, 5 nmoles/side) administration in (A) beta, (B) low-gamma, and (C) high-gamma frequency bands. Male (left panels) and female (right panels) rats are shown separately. Arrows indicate time of infusion. Data are expressed as means ± SEM.

**Supplementary Figure 4.**
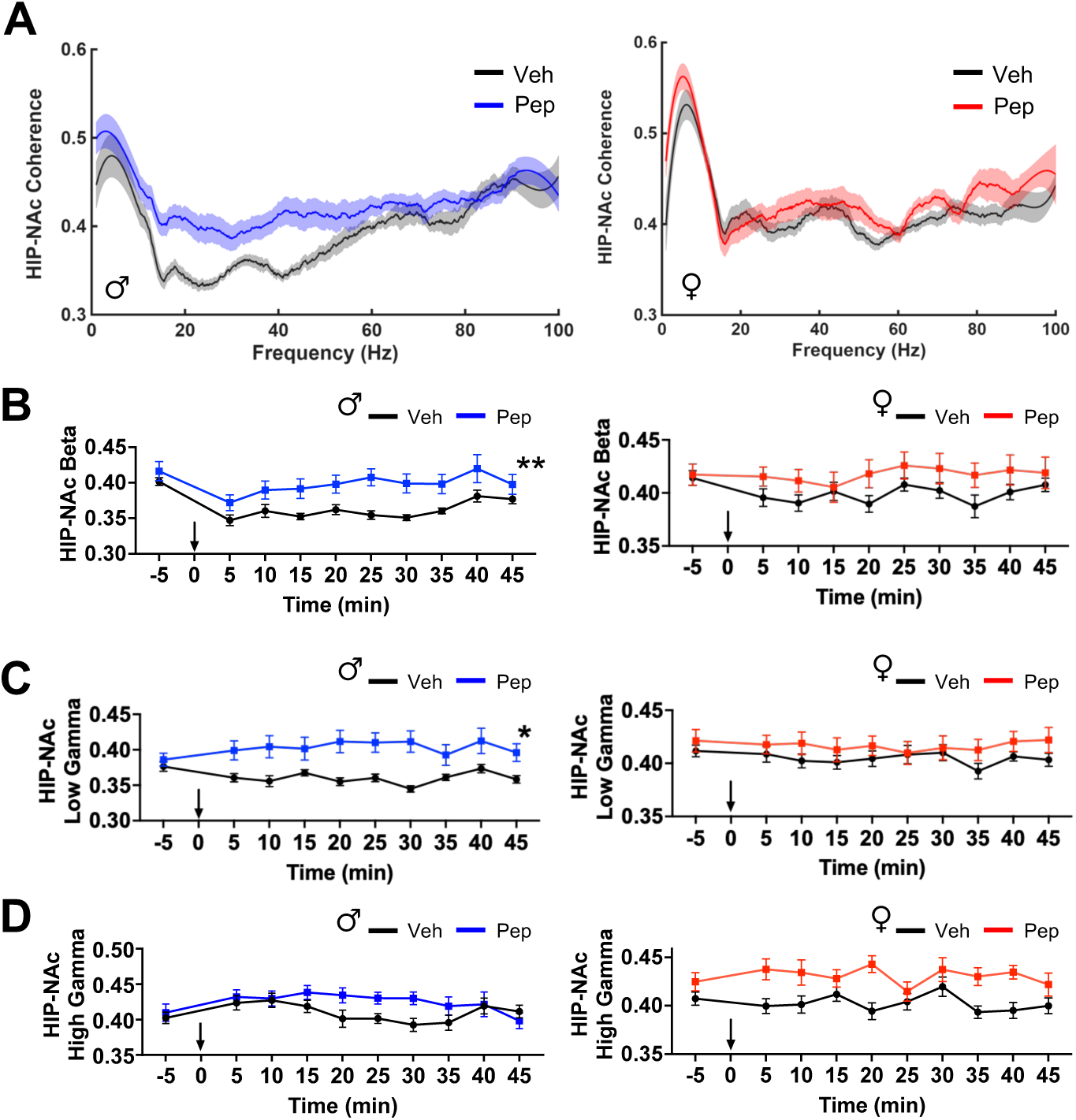
Effect of PFC EphA2R activation on beta and gamma HIP-NAc coherence. (A) Coherence spectra in male (left panel) and female (right panel) taken 15 min post intra-PFC vehicle (Veh) or peptide (Pep, 5 nmol/side) administration. Time courses of HIP-NAc coherence in (B) beta, (C) low-gamma, and (D) high-gamma frequency bands. Arrows indicate time of infusion. Data are expressed as means ± SEM. *p<0.05, **p<0.01 indicates a significant Treatment effect, linear mixed model.

**Supplementary Figure 5.**
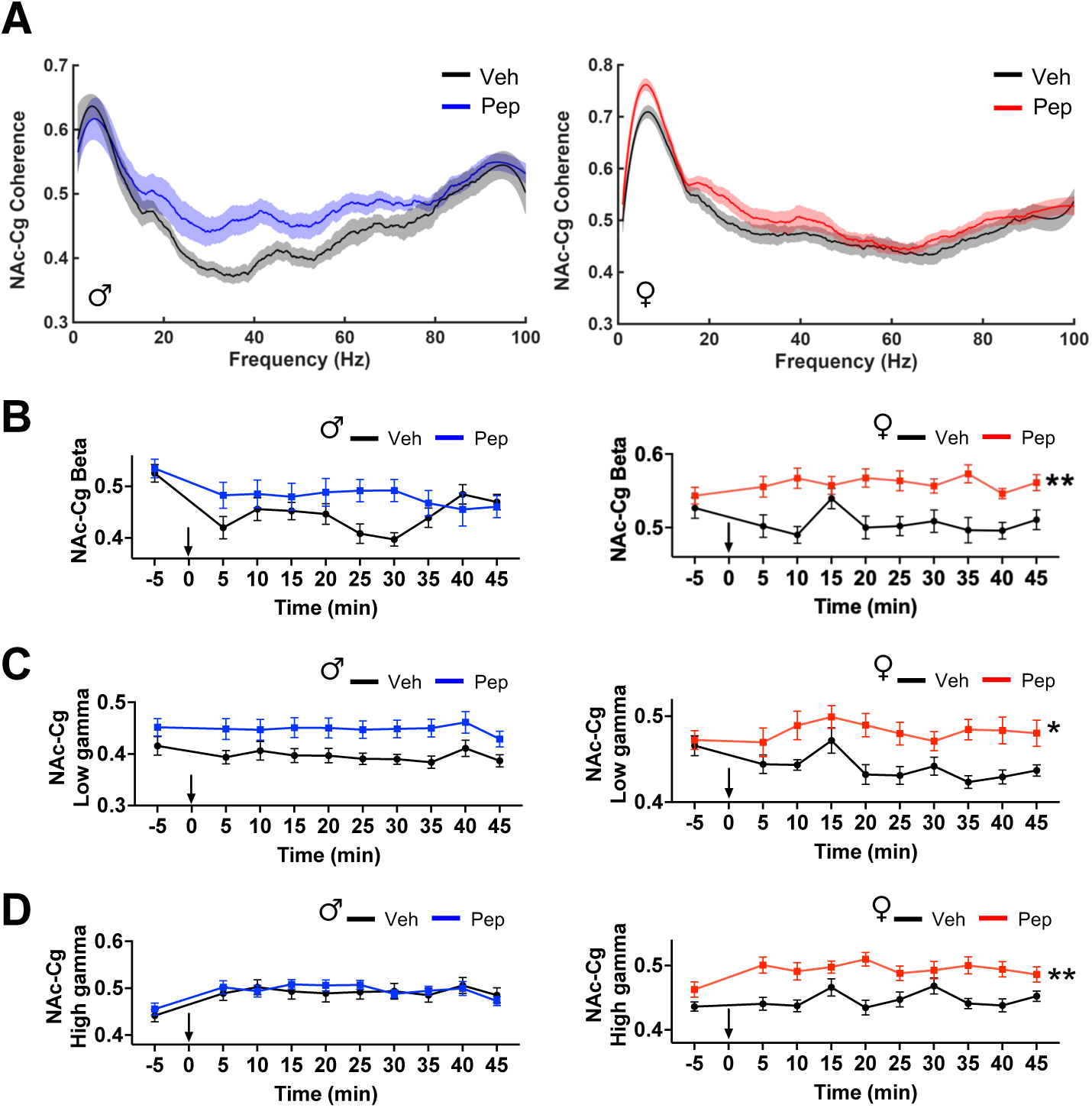
Effect of PFC EphA2R activation on beta and gamma NAc-Cg coherence. (A) Coherence spectra in male (left panel) and female (right panel) taken 15 min post intra-PFC vehicle (Veh) or peptide (Pep, 5 nmol/side) administration. Time courses of NAc-Cg coherence in (B) beta, (C) low-gamma, and (D) high-gamma frequency bands. Arrows indicate time of infusion. Data are expressed as means ± SEM. *p<0.05, **p<0.01 indicates a significant Treatment effect, linear mixed model.

**Supplementary Table 1.** Eph-ephrin associated candidate genes examined for transcriptional alterations in major depressive disorder.

| **Gene name** | **logFC** | **P value** | **Status** | **Region and Sex** |
|---|---|---|---|---|
| *Akt3* | 0.193 | 0.099 | Upregulated | ANTINS_Female |
| *Rhog* | -0.408 | 0.070 | Downregulated | ANTINS_Male |
| *Cdc42* | 0.289 | 0.033 | Upregulated | ANTINS_Male |
| *Akt1* | 0.156 | 0.094 | Upregulated | BA11_Female |
| *Efna3* | 0.284 | 0.026 | Upregulated | BA11_Female |
| *Ngef* | 0.227 | 0.011 | Upregulated | BA11_Female |
| *Akt3* | 0.155 | 0.082 | Upregulated | BA11_Male |
| *Ctnnb1* | 0.170 | 0.059 | Upregulated | BA25_Female |
| *Cdc42* | 0.443 | 0.023 | Upregulated | BA25_Male |
| *Efna5* | -0.164 | 0.023 | Downregulated | BA89_Female |
| *Akt1* | 0.181 | 0.064 | Upregulated | BA89_Female |
| *Akt3* | 0.181 | 0.040 | Upregulated | BA89_Female |
| *Cdc42* | 0.221 | 0.067 | Upregulated | BA89_Female |
| *Cldn5* | 0.367 | 0.096 | Upregulated | BA89_Female |
| *Ctnnb1* | 0.236 | 0.010 | Upregulated | BA89_Female |
| *Epha4* | 0.230 | 0.054 | Upregulated | BA89_Female |
| *EphB2* | 0.124 | 0.082 | Upregulated | BA89_Female |
| *Rac1* | 0.142 | 0.047 | Upregulated | BA89_Female |
| *Rhoa* | 0.114 | 0.061 | Upregulated | BA89_Female |
| *Akt3* | 0.162 | 0.066 | Upregulated | BA89_Male |
| *Akt3* | -0.301 | 0.040 | Downregulated | NAC_Female |
| *Epha4* | -0.577 | 0.013 | Downregulated | NAC_Female |
| *Arhgef16* | 1.177 | 0.033 | Upregulated | NAC_Female |
| *Ephb2* | 0.303 | 0.067 | Upregulated | NAC_Female |
| *Akt1* | 0.183 | 0.083 | Upregulated | NAC_Male |
| *Efna3* | 0.517 | 0.022 | Upregulated | NAC_Male |
| *Gsk3a* | 0.319 | 0.042 | Upregulated | NAC_Male |
| *Cdc42* | 0.491 | 0.026 | Upregulated | SUBIC_Female |
| *Epha4* | -0.623 | 0.012 | Downregulated | SUBIC_Male |
| *Ephb2* | -0.411 | 0.002 | Downregulated | SUBIC_Male |

**Supplementary Table 3.** Candidate genes most frequently represented within leading-edge subsets of enriched pathways.

| **Gene** | **Count** |
|---|---|
| *Akt1* | 1207 |
| *Rhoa* | 684 |
| *Ctnnb1* | 653 |
| *Rac1* | 516 |
| *Ephb2* | 381 |
| *Epha4* | 328 |
| *Cdc42* | 239 |
| *Gsk3a* | 230 |
| *Gsk3b* | 188 |
| *Akt3* | 155 |
| *Epha2* | 138 |
| *Cldn5* | 98 |
| *Akt2* | 83 |
| *Efna1* | 76 |
| *Rhog* | 71 |
| *Ngef* | 53 |
| *Efna5* | 37 |
| *Efna3* | 16 |
| *Eldn4* | 5 |
| *Arhgef16* | 3 |

